# *TEAnnotate*: a standardized workflow for automated discovery, curation, and classification of eukaryotic transposable elements

**DOI:** 10.64898/2026.12.22.772838

**Authors:** Leonid A. Sidorov, Ekaterina E. Khrameeva

**Author notes:** Corresponding author, E. E. Khrameeva.

## Abstract

**Background:** Transposable element (TE) discovery tools vary in performance across species. Combining their libraries requires resolving redundant sequences and conflicting classifications while preserving distinct TE families.

**Findings:** *TEAnnotate* is a Nextflow workflow that combines lineage-specific discovery tools, performs class-aware deduplication, filters consensus sequences by evidence of TE origin, classifies previously unassigned sequences, and masks the genome. Across six genomes used for parameter optimization, class-aware deduplication increased the number of reference families recovered as complete models from 962 to 1,017 compared with conventional sequence-based deduplication. Both *TEAnnotate* configurations outperformed the standalone tools on four of the nine held-out genomes and showed competitive performance across diverse evolutionary lineages. On maize, HiTE achieved the highest masking F1, while *TEAnnotate* with TEtrimmer recovered the most complete reference families. In a separate classifier benchmark, ensemble voting improved support-weighted TE-order F1 by 0.019-0.039 over the best individual classifier in each kingdom.

**Conclusions:** *TEAnnotate* consistently produced genome masks with the best or near-best agreement with reference annotations across diverse genomes and recorded evidence and provenance for each consensus, making the pipeline a reproducible, auditable and comparatively robust strategy for constructing TE libraries when the optimal discovery tool for a new genome is not known in advance. Even without curation, *TEAnnotate* produced consensus libraries that yielded genome masks closely matching the reference annotations. The uncurated workflow avoided the computational cost of TEtrimmer and recovered more reference families as complete models on most genomes, while optional curation produced smaller libraries for manual review.

## Background

Transposable elements (TEs) are among the most abundant components of eukaryotic genomes, and their activity affects genome structure and gene regulation [1]. Their share of the genome and their composition differ widely between species, so the first step in annotating a newly assembled genome is usually to identify its TE families and mask their copies. Annotations based on homology to libraries of other species miss lineage-specific and young families, and combining *de novo* discovery with manual curation changes both the estimated repeat content and the inferred history of TE activity [2].

*De novo* discovery tools take different routes to a TE library. RepeatModeler2 builds consensi from repeated sequences and adds structural LTR detection [3]; Earl Grey wraps it in a fully automated pipeline that extends and refines the consensi [4]; EDTA combines structure-based detectors for each TE order and is assembled from the programs that performed best against a curated rice library [5]; HiTE detects full-length elements with a dynamic boundary-adjustment approach [6]; and HELIANO is specialised for Helitrons [7]. Their accuracy depends on the TE composition of the genome: EDTA, for example, underperformed in vertebrate genomes and misclassified non-LTR retrotransposons [8], and an independent benchmark found Earl Grey on a par with RepeatModeler2 and ahead of EDTA in default settings [9]. No single tool is therefore a safe default for every lineage. Raw libraries from these tools contain redundant, fragmented, and chimeric consensi, misclassified elements, and repeats that are not TEs, such as tandem repeats, segmental duplications, and multi-copy genes. Manual curation, in which each consensus is extended, trimmed, and checked against its genomic copies, remains the gold standard [10] but does not scale to the number of genomes now being sequenced. TEtrimmer automates most of these steps and improves libraries from EDTA and RepeatModeler2 on genomes from several kingdoms [11], and MCHelper automates the curation of RepeatModeler2, EDTA, and REPET libraries, reducing their redundancy, false positives, and unclassified consensi [12]. Consensi without a recognizable coding domain often remain unclassified, and several deep-learning classifiers have been trained to assign them an order and superfamily [13–17], but most were trained on RepBase or Dfam, therefore their accuracy on new consensi is difficult to judge from published results. A cross-kingdom benchmark of such classifiers found that their performance varies strongly between superfamilies and lineages and that ensembles improve it [18].

Combining these steps for a new genome still requires choosing tools for the lineage, merging libraries without losing class information, filtering non-TE consensi, curating, and classifying, usually with *ad hoc* scripts that are hard to reproduce. Workflow managers such as Nextflow [19], together with the community standards of nf-core [20], make such multi-tool analyses portable and reproducible. Here we present *TEAnnotate*, a Nextflow pipeline that routes each genome to discovery tools suited to its kingdom, merges their libraries with a class-aware deduplication, keeps only consensi with evidence of TE origin, optionally curates them with TEtrimmer, classifies the remaining unknown consensi with a tuned ensemble of five deep-learning classifiers and masks the genome. The pipeline uses existing discovery, curation, and classification tools. What it adds is their integration into one reproducible run that keeps class information through merging and curation and records the evidence and provenance of every consensus. We evaluated its libraries, with and without automated curation, on six training genomes and on nine test genomes against curated reference libraries and against each discovery tool run alone. We also benchmark the classifier ensemble on cluster-separated, leakage-filtered test sets and report the computational cost of each stage.

## Materials and methods

### Pipeline design and implementation

*TEAnnotate* is implemented in Nextflow DSL2 [19] as a linear sequence of subworkflows: input validation, lineage-specific *de novo* discovery, library deduplication, an evidence gate, curation, classification of the remaining unknown consensi, and genome masking with visualisation and, for fungi, reports on Starships and repeat-induced point mutation (Fig. 1). Each process runs in a pinned container image (Docker or Apptainer) or, where no image exists, in a pinned Conda environment shipped with the pipeline, and the versions of all tools, models and databases used in a run are recorded with its results (Table S1). The input is a sample sheet with one row per genome, giving the assembly and the organism type (plant, animal or fungus). A curated TE library supplied by the user (–user_te_library) is merged into every sample and passes through all stages unchanged. seqkit 2.8.0 [21] reports assembly statistics as a quality-control summary.

**Figure 1:**
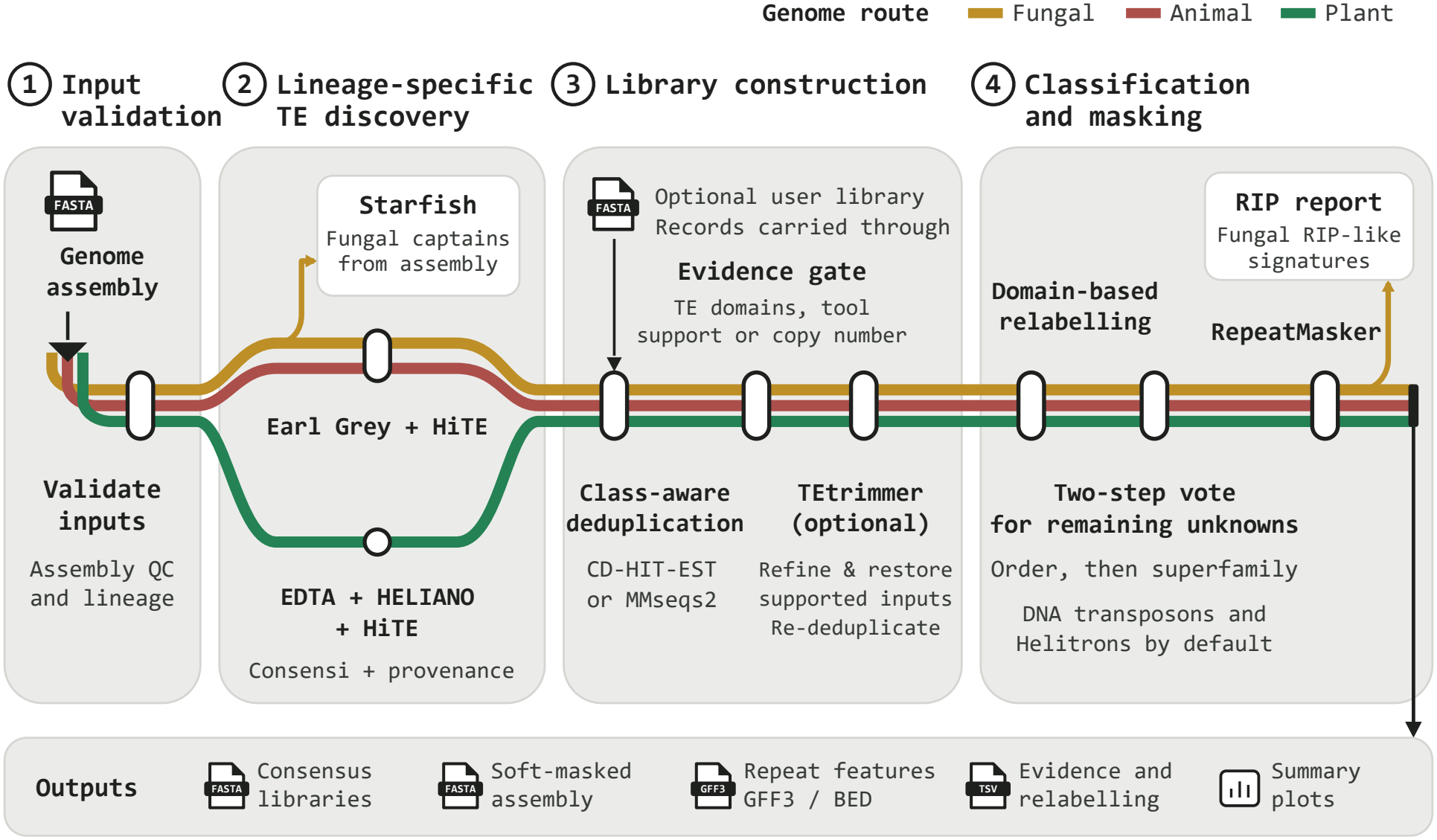
The *TEAnnotate* workflow comprises input validation, lineage-specific discovery, library construction and final annotation. Fungal runs can report Starfish captains from the assembly and RIP-like signatures from the masked annotation. The final library is supported by consensus-level evidence and relabelling records. **Alt text:** The workflow branches at discovery. Fungal and animal genomes use Earl Grey and HiTE, while plants use EDTA, HELIANO and HiTE. The routes rejoin for class-aware deduplication, evidence filtering and optional TEtrimmer curation. Domain assignments and a two-step vote label consensi before RepeatMasker produces the masked assembly and repeat annotations.

### *De novo* discovery

Each genome is automatically routed by its organism type to one of the three branches that combine tools standard for the lineage. Animals, the default route, run Earl Grey 7.2.6 [4], which builds a library with RepeatModeler2 [3] followed by the BEAT consensus extension, together with HiTE 3.3.3 [6]. Plants run EDTA 2.3.0 [5], the dedicated Helitron detector HELIANO 1.3.1 [7] and HiTE. Fungi run Earl Grey and HiTE. These tools were chosen based on published benchmarks. EDTA was assembled from structure-based programs that performed best against a curated rice library and also performed well on maize and *D. melanogaster* [5], but it underperformed on vertebrate genomes [8]; Earl Grey was benchmarked on simulated genomes and *D. melanogaster* [4] and, independently, performed similarly to RepeatModeler2 and better than EDTA in default settings [9]; HiTE outperformed RepeatModeler2 across species [6]; and HELIANO, benchmarked on rice and frog genomes, was added to the plant route to detect Helitrons [7]. As we found no comparable benchmark for fungal genomes, we used the animal combination for them. All tools run in library-only mode, and HiTE’s plant-specific settings are used only for plant genomes. Several defects of these tool releases that silently remove whole TE classes are corrected at run time; they are documented in the repository. The libraries of all tools are concatenated, and a provenance table records which tool produced each sequence.

### Library deduplication

The raw library and the optional user library are clustered with CD-HIT-EST 4.8.1 [22] under the 80-80-80 family rule [10, 23]. CD-HIT keeps the longest member of each cluster with that member’s own label, so the minority class of a mixed cluster is lost, as are the labels of classified members when the representative is unclassified. A refinement step therefore relabels unclassified representatives from their classified members (majority weighted by length), keeps the longest member of every other class as a family of its own, and cuts insertions of one class out of consensi of another: a segment of at least 500 bp shared at *≥*80% identity that covers at most half of the host consensus is removed, and the remaining fragments keep the host’s label. A cluster that contains a user record keeps that record as its representative. Libraries of 20,000 or more sequences are clustered with MMseqs2 [24] instead (–dedup_mmseqs_min_seqs): a nucleotide search on both strands at the same identity and coverage thresholds, followed by the greedy, longest-first assignment of CD-HIT, because CD-HIT-EST runs its first batch of the longest sequences on a single thread and could not finish within the 72-h limit on the maize library. On rice without TEtrimmer, both deduplication methods gave a harmonised F1 of 0.925 at three decimals, with 656 perfect families after MMseqs2 and 635 after CD-HIT-EST.

### Evidence gate

*De novo* libraries contain consensi that are not TEs or whose TE origin is unsupported, such as tandem repeats, segmental duplications, multi-copy genes and fragments, which account for most of the false-positive masking on our train genomes. The gate assigns to every consensus the strongest of three kinds of evidence. The strongest evidence is a TE protein domain, found with TEsorter 1.5.1 [25] against REXdb [26] or with hmmsearch from HMMER 3.4 [27, 28] against a TE-specific subset of Pfam-A 38.2 [29] on six-frame ORF fragments. The Pfam subset detects divergent elements that the clade-level REXdb profiles miss. The second type of evidence is support from another discovery tool, whose library covers at least 50% of the consensus at *≥*80% identity. The third-best evidence is the copy number: at least two full-length genomic copies (*≥*75% identity over *≥*90% of the consensus) or at least five copies covering half of it at *≥*70% identity. The partial-copy criterion keeps old families that have decayed into fragments, a pattern that repeat-induced point mutation makes extreme in many fungi. Consensi with no evidence are removed. Non-TE repeats, such as satellites, simple repeats, rRNAs, are set aside in a separate library. An unclassified consensus with a TE domain takes the class of that domain. If the domain search fails, no consensus is removed for lack of evidence.

### Curation

Within *TEAnnotate*, the gated library can be curated against its genome using TEtrimmer 1.7.2 [11]. TEtrimmer’s own final merge is length-based and loses minority classes in the same way as CD-HIT, so the pipeline post-processes its unmerged consensi instead: low-confidence consensi are removed, a label is corrected when a consensus was rebuilt from an element of another class, and gated inputs with domain or sequence evidence for which TEtrimmer produced no consensus are restored, because TEtrimmer otherwise drops low-copy and degraded families. The retained consensi, the restored inputs and the user’s records are then pooled and deduplicated with the class-aware procedure described above, which takes the place of TEtrimmer’s merge. User records are kept exactly as provided and represent the original clusters. Finally, a consensus whose TE domains contradict its label acquires the class of the domains. By default, *TEAnnotate* passes the evidence-filtered consensus library directly to classification. Users can enable TEtrimmer curation before classification with –enable_tetrimmer. We benchmarked both configurations to assess what automated curation adds (see the Results section).

### Classification

Consensi that remain unclassified after domain-based labelling are passed to an ensemble of deep-learning classifiers, while existing labels are retained. Five classifiers are integrated: TEclass2 [14], DeepTE [13], CREATE [16], NeuralTE [15] and Terrier [17]. *TEAnnotate* runs only the subset selected for the sample’s kingdom: TEclass2, CREATE, NeuralTE and Terrier for plants; TEclass2, NeuralTE and Terrier for animals; and CREATE, NeuralTE and Terrier for fungi. Votes are combined in two steps (–ensemble_method two_step, the default). A weighted vote first chooses the order, and a second vote among the classifiers that predicted this order chooses the superfamily, so that a superfamily of another order cannot win; classifiers abstain from voting on low-confidence predictions (see weights and thresholds in Table S2). By default, a vote may relabel a consensus only as a DNA transposon or a Helitron. The consensi that reach the ensemble lack a detectable coding domain, which is expected for non-autonomous TIR elements and Helitrons, whereas LTR and LINE calls for such sequences fell almost entirely outside the corresponding reference annotations in the train genomes.

### Masking and visualization

The final library is used to mask the genome with RepeatMasker 4.1.7-p1 [30] and RMBlast 2.14.1+ [31] (Dfam TE Tools 1.89.2) with simple-repeat detection enabled, so that tandem and interspersed repeats are reported together. The pipeline returns the soft-masked genome, RepeatMasker tables, GFF3 and BED annotations, and the library at each stage with its evidence and relabelling reports. It also generates a Kimura-divergence repeat landscape, a TE-density karyoplot and a masking summary.

### Fungal reports

Two analyses specific to fungi are performed, one at the start and one at the end of the fungal route. The first runs Starfish 1.1.0 [32] on the genome alongside *de novo* discovery (it can be turned off with –skip_starfish). Starfish predicts the tyrosine-recombinase “captain” genes of Starships *de novo* and reports them together with their genomic neighbourhoods; its results are not included in the library. Starfish determines element boundaries by aligning a captain region to an empty insertion site, normally in another genome, so analysis of a single assembly usually identifies captains but no complete elements.

The second analysis follows genome masking and measures repeat-induced point mutation (RIP) in three complementary ways. RIP is a fungal genome defence mechanism that introduces C*→*T transitions into duplicated DNA, mostly at CpA sites. For every TE copy, the RepeatMasker alignment to its consensus is examined base by base, and C*→*T transitions at consensus CpA sites (G*→*A at TpG on the other strand) are compared with all other C*→*T and G*→*A transitions to calculate a per-site enrichment of RIP-type mutations using a method adapted from the alignment-based approach of RIPCAL [33]. For each copy, we also calculate the RIP product index (TpA/ApT), the substrate index ((CpA+TpG)/(ApC+GpT)) and their difference, the composite index [34, 35]. A copy is considered RIP-affected when its product index is at least 1.15 and its substrate index is at most 0.75, which also makes its composite index positive. We chose these conservative values from the range of thresholds evaluated with The RIPper [36]. A family is considered RIP-affected if it has at least three indexed copies, of which at least half are RIP-affected. Finally, 1-kb windows spaced 500 bp apart are scored using the same thresholds, and runs of at least seven consecutive positive windows (4 kb) are reported as large RIP-affected regions, as in The RIPper [36].

### Benchmarking datasets

The pipeline was developed using six genomes with independently curated TE libraries (hereafter referred to as train genomes), two per kingdom: *Arabidopsis thaliana* and rice (*Oryza sativa*), *Drosophila melanogaster* and *Caenorhabditis elegans*, and the fungi *Zymoseptoria tritici* and *Septoria linicola* (Table 1). Nine other genomes were reserved for independent evaluation. Their discovery libraries were generated before the held-out genomes were evaluated. For maize, we used the same scoring protocol, with MMseqs2-based deduplication and TEtrimmer run in separate chunks to process the larger library. The benchmark-specific TEtrimmer wrapper loaded the merged chunk output with –continue_analysis before the pipeline post-processing stages. *C. elegans*, *C. briggsae*, chicken, zebra finch and mouse were evaluated against RepBase 29.10 species libraries that also include entries from ancestral clades, following the selection procedure of RepeatMasker -species. *Blumeria hordei*, *Chlamydomonas reinhardtii* and *Ectocarpus* sp. 7 were evaluated against published manually curated libraries [37–39], and *A. thaliana*, rice and maize against libraries distributed with EDTA [5]. The *D. melanogaster* reference matches the FlyBase canonical sequence set v10.2 [40]. Zebrafish and the two fungal train genomes were evaluated against curated Dfam 4.0 clade extracts [41]. The fungal extracts contain entries from the *Z. tritici* pangenome library [42] and the two sequenced *S. linicola* strains [43]. The curated rice and maize libraries were used in the development and evaluation of EDTA [5].

**Table 1:** Genomes and reference TE libraries. Train genomes were used to build and tune the pipeline. Held-out genomes were reserved for independent evaluation. For maize, we used the later library workflow described in the Methods. Genome size is the total length of the analysed assembly, calculated using seqkit. Library sizes correspond to the total number of records in the scoring FASTA files. Table S9 provides the source files, releases, record breakdowns and full SHA-256 values. The first 12 characters of each SHA-256 value are shown here.

| Species | Assembly | Accession | Size (Mb) | Reference library (records) | SHA-256 prefix | Route |
|---|---|---|---|---|---|---|
| *Development* |  |  |  |  |  |  |
| *Arabidopsis thaliana* | TAIR10.1 | GCF_000001735.4 | 119.7 | EDTA athrep, 013462e [5] (505) | 16a2f676dc2b | plant |
| *Oryza sativa* | IRGSP-1.0 | GCF_001433935.1 | 374.4 | EDTA riceTElib 7.0.0 [5] (2,627) | bb470806821d | plant |
| *Drosophila melanogaster* | Release 6 | GCF_000001215.4 | 143.7 | FlyBase v10.2 [40] (127) | 8f06ef5d5010 | animal |
| *Caenorhabditis elegans* | WBcel235 | GCF_000002985.6 | 100.3 | RepBase 29.10 [44] (187) | d7c9e1708213 | animal |
| *Zymoseptoria tritici* | IPO323 (MYCGR v2.0) | GCF_000219625.1 | 39.7 | Dfam 4.0 [41, 42] (324) | d561fa0c5b37 | fungus |
| *Septoria linicola* | SE15195 | GCA_024114885.1 | 39.6 | Dfam 4.0 [41, 43] (43) | 57b45e28ec44 | fungus |
| *Held-out* |  |  |  |  |  |  |
| *Chlamydomonas reinhardtii* | v5.5 | GCF_000002595.2 | 111.1 | Craig et al. (2021) [38] (322) | 9b234c71f5fb | plant |
| *Zea mays* | B73 RefGen_v5 | GCF_902167145.1 | 2,182.8 | MTEC 02052020 [5] (1,477) | 4173cec5fea1 | plant |
| *Caenorhabditis briggsae* | CB4 | GCF_000004555.2 | 108.4 | RepBase 29.10 [44] (233) | c5ff23c72a5f | animal |
| *Gallus gallus* | GRCg6a | GCF_000002315.5 | 1,065.4 | RepBase 29.10 [44] (232) | 0d890d15ae95 | animal |
| *Taeniopygia guttata* | taeGut3.2.4 | GCF_000151805.1 | 1,232.1 | RepBase 29.10 [44] (416) | d848f0c7d142 | animal |
| *Mus musculus* | GRCm39 | GCF_000001635.27 | 2,728.2 | RepBase 29.10 [44] (1,243) | 4ad7f65cecdc | animal |
| *Danio rerio* | GRCz12tu | GCA_049306965.1 | 1,679.2 | Dfam 4.0 [41] (1,740) | e81eb9b0f474 | animal |
| *Blumeria hordei* | DH14 (BGH_DH14_v4) | GCA_900239735.1 | 124.5 | Qian et al. (2023) [37] (353) | d04dd73a23c2 | fungus |
| *Ectocarpus* sp. 7 | Ec32 | GCA_004764655.1 | 195.8 | Dinatale et al. (2025) [39] (628) | 45afdfb45394 | animal |

### Library evaluation

*TEAnnotate*, with and without TEtrimmer, was compared with standalone runs of Earl Grey, EDTA and HiTE on every genome, and of HELIANO on all train genomes and on the two held-out plant-route genomes, using the versions integrated in the pipeline. Following the EDTA benchmark [5], each library, including the reference library, was used to mask the corresponding genome with RepeatMasker [30] under identical settings. Each resulting annotation was compared with the reference annotation using EDTA’s lib-test.py, which reports sensitivity, precision and F1 for each TE class and for all repeats. For each genome, we calculated TE-group macro-F1 as the unweighted mean of the base-level masking F1 scores for LTR retrotransposons, non-LTR retrotransposons, terminal inverted repeat elements (including MITEs), and Helitrons. A group absent from the reference annotation contributed an F1 score of zero to the four-group mean, even when it was also absent from the predicted annotation. lib-test.py excludes from the truth set reference annotations with labels that match none of its class patterns (e.g. unknown, satellite or bare DNA), while test annotations in these regions still count as false positives. We therefore also report a harmonised score (any_dontcare), in which bases annotated in the test set in reference regions labelled unknown or unspecified count as neither true nor false positives. To assess whether a library contains complete family models, the library itself was also masked with the reference library, and every reference family was classified as perfect, good, present or not found following Flynn et al. [3].

Computational cost was calculated from the Nextflow execution traces as CPU-hours (task wall-clock time multiplied by the measured CPU utilisation) for every task of the discovery tools and the library stages. The computational cost of genome masking is reported separately. On the train genomes, each discovery tool was run independently with the same CPU allocation as in the *TEAnnotate* pipeline (32 CPUs for Earl Grey and EDTA, 16 for HiTE and HELIANO), and the library stages of the corresponding route were run on these libraries. For the held-out genomes, the costs were obtained from the original discovery runs and the subsequent library-stage runs.

### Pipeline development protocol

We used the six train genomes to evaluate the pipeline filters and thresholds, assessing harmonised all-repeat F1 and perfect family recovery. The classification vote weights were tuned separately on the classifier training sets. We use an absolute F1 difference of 0.01 as a descriptive cutoff for reporting small differences. Comparisons of pipeline configurations are based on one scored run per configuration and genome. The copy-number thresholds of the evidence gate were re-evaluated on all six train genomes, using the final development version without TEtrimmer, with thresholds of one to three full-length and zero, five or ten partial copies (Table S3). No alternative threshold combination increased F1 by more than 0.01 compared with the default settings on any genome (the largest gain was 0.008, on *C. elegans*), whereas requiring a single full-length copy added mostly false positives (F1 decreased from 0.844 to 0.801 on *A. thaliana* and 0.925 to 0.907 on rice) and requiring three resulted in the loss of complete families (the number of perfect families decreased from 188 to 166–169 on *A. thaliana* and from 635 to 576–594 on rice).

### Classifier benchmark

The ensemble was benchmarked separately on classified consensi from the automatically curated PanTEon database v1.5.1 [18], and, for fungi, from MycoMobilome v1.1, whose consensi are computationally curated [45]. From MycoMobilome we used the 37,615 consensi from its clustered protein-evidence library whose classification is supported by hits to TE proteins and includes a TE order assignment. Neither set of labels was validated manually, so the benchmark measures agreement with unconfirmed labels. Because several classifiers were trained on RepBase or Dfam, consensi matching RepBase 29.10 or curated Dfam 3.8 with *≥*70% identity and *≥*50% coverage (MMseqs2 [24]) were removed: 7,307 of 18,511 plant (39%), 27,907 of 66,075 animal (42%) and 1,388 of 4,319 fungal (32%) PanTEon consensi, and 3,449 of the 37,615 MycoMobilome consensi (9%). The remaining 11,204 plant, 38,168 animal and 37,097 fungal consensi (34,166 of them from MycoMobilome) were clustered with MMseqs2 at 50% identity and 50% coverage, and whole clusters were assigned to either the training or the test set, so that no test consensus shares a cluster with a training consensus. Because TEclass2 was also trained on the uncurated families of Dfam 3.7 [14], consensi matching any of its 3,437,914 curated and uncurated families at *≥*70% nucleotide identity over *≥*50% of the length of the query consensus were then removed from both sets: 1,516 plant (14%), 18,173 animal (48%) and 56 fungal consensi (0.2%), all of which matched uncurated families. This left 4,781, 9,629 and 18,397 training and 4,907, 10,366 and 18,644 test consensi for plants, animals and fungi (Table S4). The filters remove only matches above these thresholds, so test consensi may still be distantly related to training sequences. Reference and predicted labels were mapped to a common classification scheme for orders and superfamilies, in which L2 is merged with CR1 and Jockey with I. On the training set, every subset of the five classifiers was evaluated with weights of 1, 1.5 or 2 per classifier, a minimum weighted vote fraction of 0.3–0.6 and a minimum of one or two agreeing classifiers, maximising the support-weighted F1 over orders with at least 20 sequences, with an abstention counted as a miss. The superfamily step was then optimized with the order step fixed. The optimised voting schemes were evaluated once on the test set and compared with each individual classifier, with 95% confidence intervals estimated from 1,000 bootstrap resamples of whole clusters. The difference in F1 between the two-step vote and the best single classifier on the test set was assessed with a paired bootstrap: whole clusters were resampled 2,000 times, and both methods were scored on the same resampled consensi.

To measure the effect of the ensemble on genome annotation, we used the same TEtrimmer-curated *C. briggsae* library immediately before and after the two-step vote, with domain-based relabelling applied in both cases. We verified that the consensus sequences, their identifiers and order were identical. We masked the CB4 assembly with the pre-vote library using the same RepeatMasker container and parameters as in the held-out benchmark and reused the corresponding benchmark mask for the post-vote library. Both annotations were scored against the same reference mask using the harmonised workflow described above. We calculated the total length of the union of masked intervals for all hits, for hits with a recognised TE class, and for hits from consensi submitted to the ensemble or relabelled by it, counting each base once within each category.

## Results

### Accuracy on the train genomes

We report results for both configurations, with and without TEtrimmer curation. Where a single value is given, it refers to the configuration with TEtrimmer. On four of the six train genomes, *TEAnnotate* produced the most accurate library (Table 2, Fig. 2A,C): its harmonised all-repeat F1 was 0.846 on *A. thaliana* (HiTE, the best single tool, 0.815), 0.926 on *O. sativa* (HiTE 0.916), 0.910 on *D. melanogaster* (HiTE 0.899) and 0.767 on *C. elegans* (HiTE 0.752). Without TEtrimmer, TEAnnotate also outperformed all standalone tools on these four genomes, although the difference on *C. elegans* was only 0.001 (0.753 against 0.752 for HiTE), and also on *Z. tritici* (0.917 against 0.910 for Earl Grey; 0.891 with TEtrimmer). On *S. linicola*, whose reference library contains only 43 families, both configurations scored 0.017 below HiTE (0.896 against 0.913). The improvements in sensitivity and precision varied across genomes. The library recovered more of the reference than HiTE on *A. thaliana* (sensitivity 0.84 against 0.74) and *C. elegans* (0.83 against 0.75), at some cost in precision (0.85 against 0.91 and 0.71 against 0.76). On *D. melanogaster* it achieved nearly the same sensitivity as Earl Grey (0.97 against 0.98) while raising precision from 0.79 to 0.85, and on *O. sativa* it achieved sensitivity close to that of Earl Grey (0.92 against 0.93) and precision close to that of HiTE (0.94 against 0.95). TEtrimmer lowered sensitivity from 0.88 to 0.83 on both *Z. tritici* and *C. elegans*. Precision remained at 0.96 on *Z. tritici*, which is why the library without TEtrimmer scored best there, but rose from 0.66 to 0.71 on *C. elegans*, increasing F1 from 0.753 to 0.767. The lower F1 compared with HiTE on *S. linicola* was due to lower precision (0.83 against 0.89), not sensitivity (0.98 against 0.94).

**Figure 2:**
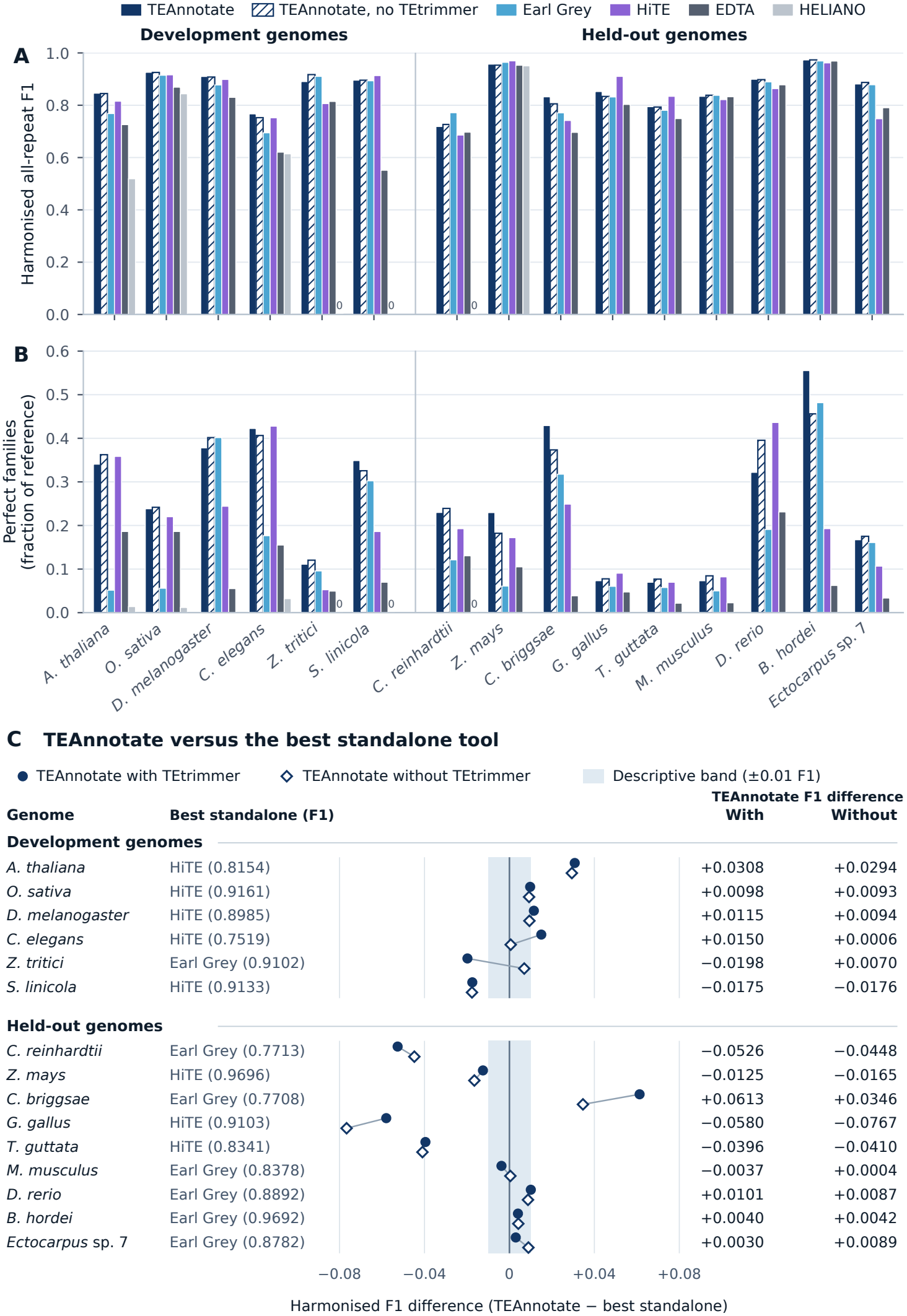
Library accuracy on the train and test genomes. (A) Harmonised all-repeat F1 of each library against the reference annotation. (B) Reference families recovered perfectly [3], as a fraction of the reference FASTA records. Bars start at zero; the hatched bar is *TEAnnotate* without TEtrimmer. HELIANO was run on every train genome and on both plant-route held-out genomes; it found no Helitron on *D. melanogaster* (no bar), and on *Z. tritici*, *S. linicola* and *C. reinhardtii* its F1 was at most 0.003 and it recovered no perfect family (marked 0). (C) Difference in harmonised all-repeat F1 between each *TEAnnotate* configuration and the highest-scoring standalone tool evaluated on the same genome. The second column names that tool and gives its F1 in parentheses. Filled circles show *TEAnnotate* with TEtrimmer and open diamonds show *TEAnnotate* without TEtrimmer. Positive values favour TEAnnotate. The vertical line marks equal scores and the shaded band spans ±0.01 F1 as a descriptive guide. **Alt text:** Bars compare harmonised all-repeat F1 (A) and the fraction of reference families recovered perfectly (B) across six development and nine held-out genomes. In C, each genome has two points relative to its best standalone tool: a filled circle with TEtrimmer and an open diamond without it. Points to the right of zero favour TEAnnotate. Both configurations show their largest gain in *C. briggsae* and their largest shortfall in chicken. curation itself varied by species. With ensemble classification enabled in both configurations, adding TEtrimmer raised macro F1 from 0.738 to 0.764 in *A. thaliana* and lowered it from 0.781 to 0.583 in *D. melanogaster*. To isolate the effect of ensemble classification, we compared masks generated from the same consensus sequences before and after relabelling in the configuration without TEtrimmer. The largest change occurred in *D. melanogaster*, where ensemble relabelling of five of 289 consensi on the branch without TEtrimmer raised Helitron F1 from 0 to 0.701 and TE-group macro F1 from 0.612 to 0.781. The absolute change in macro F1 was below 0.007 in each of the other five genomes.

**Table 2:** Library performance on the six train genomes. Each entry gives the harmonised all-repeat F1 for genome masking followed by the number of perfectly recovered reference families. Results are shown for the standalone tools and for *TEAnnotate* with and without TEtrimmer. A dash indicates that HELIANO detected no Helitrons in *D. melanogaster*. The highest value for each metric within each genome is shown in bold.

|  | Plants |  | Animals |  | Fungi |  |
| Method | *A. thaliana* | *O. sativa* | *D. melanogaster* | *C. elegans* | *Z. tritici* | *S. linicola* |
|---|---|---|---|---|---|---|
| Reference records | 505 | 2,627 | 127 | 187 | 324 | 43 |
| *TEAnnotate* | **0.846** / 172 | **0.926** / 626 | **0.910** / 48 | **0.767** / 79 | 0.891 / 36 | 0.896 / **15** |
| *TEAnnotate* , no TEtrimmer | 0.845 / **183** | 0.925 / **635** | 0.908 / **51** | 0.753 / 76 | **0.917** / **39** | 0.896 / 14 |
| Earl Grey | 0.768 / 26 | 0.915 / 147 | 0.878 / **51** | 0.695 / 33 | 0.910 / 31 | 0.893 / 13 |
| HiTE | 0.815 / 181 | 0.916 / 578 | 0.899 / 31 | 0.752 / **80** | 0.806 / 17 | **0.913** / 8 |
| EDTA | 0.726 / 94 | 0.869 / 489 | 0.830 / 7 | 0.621 / 29 | 0.814 / 16 | 0.551 / 3 |
| HELIANO | 0.519 / 7 | 0.844 / 31 | – | 0.614 / 6 | 0.003 / 0 | 0.000 / 0 |

At the family level (Fig. 2B), *TEAnnotate* recovered the largest number of perfect reference families on *O. sativa* (626 against 578 for HiTE), *Z. tritici* (36 against 31 for Earl Grey) and *S. linicola* (15 against 13). Without TEtrimmer, it also performed best on *A. thaliana* (183, against 181 for HiTE and 172 with TEtrimmer) and matched Earl Grey on *D. melanogaster* (51, against 48 with TEtrimmer). Both configurations recovered fewer perfect families than HiTE on *C. elegans* (79 and 76 against 80). Earl Grey, which builds complete models of high-copy families, recovered relatively few perfect families on the plant genomes (26 of 505 on *A. thaliana*, 147 of 2,627 on *O. sativa*), whereas HiTE performed well on these genomes and on *C. elegans* but recovered few complete families on *D. melanogaster* and the fungal genomes. By combining the tools, *TEAnnotate* matched or exceeded the best standalone tool in perfect family recovery on three genomes with TEtrimmer and on five without it.

Across TE orders (Figs. S1 and S2), the results for Helitrons were unstable, because there are few copies in some lineages. In *D. melanogaster*, ensemble relabelling in the workflow without TEtrimmer increased Helitron F1 from 0 to 0.701. In the plant genomes, which have multiple copies, *TEAnnotate* outperformed the best standalone tool on *A. thaliana* (0.66 against 0.60 for HiTE) but not on *O. sativa* (0.47 against 0.65). HELIANO targets Helitrons, so its order-specific F1 is more informative than its all-repeat F1 (Table 2). For Helitrons, it achieved an F1 of 0.38 on *A. thaliana* and 0.14 on *O. sativa*, against 0.60 and 0.65 for HiTE. In the development runs without TEtrimmer, adding HELIANO to the EDTA and HiTE libraries raised harmonised all-repeat F1 from 0.832 to 0.845 on *A. thaliana* and from 0.921 to 0.925 on rice. Helitron F1 increased from 0.584 to 0.605 on *A. thaliana* and decreased from 0.657 to 0.482 on rice. Perfect family recovery changed from 186 to 183 on *A. thaliana* and from 615 to 635 on rice. Across the six train genomes, *TEAnnotate* with TEtrimmer ranked among the top two methods for TIR annotation when compared with the standalone tools. It achieved the highest TIR F1 in *A. thaliana* (0.63 versus 0.56 for HiTE) and ranked second on the other five genomes, with the largest gaps to the leading tool in *Z. tritici* (0.58 versus 0.73 for Earl Grey) and *D. melanogaster* (0.59 versus 0.70 for HiTE). Across the nine held-out genomes, the same configuration ranked first on four and second on three. Its largest gains over the best standalone tool were in *C. briggsae* (0.782 versus 0.702 for HiTE) and *Ectocarpus* sp. 7 (0.575 versus 0.491 for HiTE). For TIR annotation, *TEAnnotate* without TEtrimmer outperformed every standalone tool on seven of the 15 genomes and was outperformed by only one tool on each of the other eight. In single-assembly analyses of the two fungal train genomes, Starfish identified 11 candidate Starship captain genes in *Z. tritici* and two in *S. linicola*.

### Contribution of individual library-construction steps

We compared raw concatenation, conventional sequence-based deduplication, class-aware deduplication and evidence-based filtering, followed by ensemble classification with or without prior TEtrimmer curation, across six train genomes (Table S5). Conventional CD-HIT-EST deduplication reduced both TE-group macro F1 and the number of perfectly recovered reference families on every genome. Relative to conventional deduplication, class-aware deduplication increased macro F1 on all six genomes and raised the total number of perfectly recovered families from 962 to 1,017. Across the six train genomes, 57 reference families gained a perfect match after class-aware deduplication, including 46 in *O. sativa*. Two reference families lost their perfect matches, giving a net gain of 55. The retention of intact consensi from mixed-class clusters accounted for 52 of the 57 gains. The remaining five came from splitting consensi, all in rice. Evidence-based filtering further increased macro F1 in five genomes and left it unchanged in *S. linicola*. In *A. thaliana*, filtering reduced the library from 1,006 to 651 consensi, retained all 183 perfectly recovered families and raised macro F1 from 0.682 to 0.738. In *O. sativa*, filtering reduced the library from 9,301 to 4,723 consensi and raised macro F1 from 0.683 to 0.725, while the number of perfectly recovered families fell from 652 to 635.

TEtrimmer curation and post-processing reduced library size in all six genomes (Table S5). The number of perfectly recovered families rose from 76 to 79 in *C. elegans* and from 14 to 15 in *S. linicola*, and fell in the other four genomes. After ensemble classification, the curated libraries achieved higher macro F1 than raw concatenation in four of the six genomes. The contribution of

### Curation and evidence gating

TEtrimmer curation produced markedly smaller libraries but rarely more accurate ones. It reduced the number of consensi by 20–37% on the train genomes (e.g. 521 against 651 on *A. thaliana*, 2,955 against 4,723 on *O. sativa*) and by 16–39% on the held-out genomes, while changes in harmonised F1 ranged from *−*0.027 (*Z. tritici*) to +0.027 (*C. briggsae*); the absolute change was at most 0.01 on 11 of the 15 genomes, and F1 increased by more than 0.01 only on *C. elegans*, *C. briggsae* and chicken. It reduced the number of perfect families on ten genomes, with the largest losses in zebrafish (560 against 688) and mouse (91 against 105), where part of the loss was due to a shift from perfect to good families (318 against 270 and 77 against 39 good families, respectively). The number increased on five genomes, with the largest gains in maize (339 against 269), *B. hordei* (196 against 161) and *C. briggsae* (100 against 87). Post-processing restored 4,762 consensi on maize and 13 to 136 on each other held-out genome that had passed the evidence gate but for which TEtrimmer had produced no consensus.

On the nine held-out genomes, the evidence gate removed between 3 of 558 deduplicated consensi (0.5%, *B. hordei*) and 83 of 361 (23%, chicken), except on *C. reinhardtii*, where it removed 476 of 707 (67%); 0 to 84 further consensi were set aside as non-TE repeats. TE domains supported between 11% (*C. briggsae*, 42 of 378 retained consensi) and 62% (*B. hordei*, 343 of 555) of the retained consensi. Copy number evidence alone accounted for between 15% (*B. hordei*) and 68% (zebra finch) of the retained consensi, including 45–68% in the vertebrate and nematode genomes.

Across the six train genomes, 2,190 reference families met the recovery threshold before evidence filtering and 1,899 met it afterwards. We counted a reference family as detected when alignments from one or more library consensi, each with less than 20% divergence, together covered more than 80% of the reference sequence. Of the families detected before filtering, 296 fell below the threshold, including 267 in *O. sativa*. Five additional rice families met the threshold after filtering. Losses varied by TE group, from 3.0% of previously detected LTR families (28/946) to 21.6% of TIR families (187/864) and 30.1% of Helitron families (59/196). Among families assigned to one of the four TE groups, losses were less frequent for those with 1–4 annotated copies (4/241) than for those with at least 20 (252/1,434). Families whose annotated copies had a mean divergence of at least 20% from the reference consensus were lost more frequently than those with less than 5% divergence (36/153 versus 6/318), although all 36 losses in the high-divergence group occurred in rice.

Of the 2,097 consensi retained solely on copy-number evidence, 117 (5.6%) had at least one genomic copy with at least half of its length covered by an independently annotated host coding sequence. Across the five genomes with independent annotations of simple repeats, low-complexity sequences and satellites, 46 of 2,070 consensi retained solely on copy-number evidence (2.2%) had a copy meeting the same overlap criterion for one of these repeat types. To measure the contribution of copy-number evidence to masking, we disabled both copy-number criteria and rescored the libraries immediately after filtering. For rice, a masking score was available only for the configuration with both copy-number criteria enabled. Across the five genomes with paired masks, TE-group macro F1 decreased by 0.047 in *S. linicola*, 0.039 in *Z. tritici*, 0.023 in *C. elegans* and 0.007 in *D. melanogaster*, and increased by 0.0045 in *A. thaliana*. Retaining consensi supported by copy number alone therefore improved TE-group annotation accuracy in four of the five train genomes tested, with the largest gains in macro F1 in the two fungal genomes.

### Classification of unknown consensi

On the cluster-separated test sets, the two-step vote showed better agreement with the benchmark labels than the best single classifier in every kingdom at the order level, and in animals and fungi also at the superfamily level (Fig. 3). At the order level, where both ensemble voting schemes are identical, its support-weighted F1 was 0.965 (95% CI 0.958–0.971) for plants against 0.946 for NeuralTE, 0.890 (0.880–0.900) for animals against 0.851 for Terrier, and 0.918 (0.913–0.922) for fungi against 0.887 for NeuralTE; the paired differences were 0.019 (95% CI 0.013–0.024), 0.039 (0.034–0.046) and 0.031 (0.027–0.035; Table S6). At the superfamily level, it reached 0.942 (0.934–0.949) for plants against 0.938 for NeuralTE, 0.890 (0.880–0.898) for animals against 0.875 for Terrier, and 0.913 (0.907–0.918) for fungi against 0.904 for NeuralTE, with paired differences of 0.003 (*−*0.001 to 0.007), 0.015 (0.010–0.021) and 0.009 (0.007–0.012). For plants, the confidence interval for the gain at the superfamily level therefore included zero. The second voting step had the largest effect in animals, where a single weighted vote over orders and superfamilies together reached an F1 of only 0.824 at the superfamily level, below that of Terrier alone. The ensembles abstained from classifying 1.4%, 6.6% and 1.7% of the plant, animal and fungal test consensi at the order level. Macro-F1, which weights all classes equally, ranked the methods similarly at the order level (0.917, 0.829 and 0.805 for the ensemble); at the superfamily level it fell to 0.629 for fungi, where rare superfamilies such as CR1, I, R1 and ERV (25–53 test consensi each) had an F1 below 0.1.

**Figure 3:**
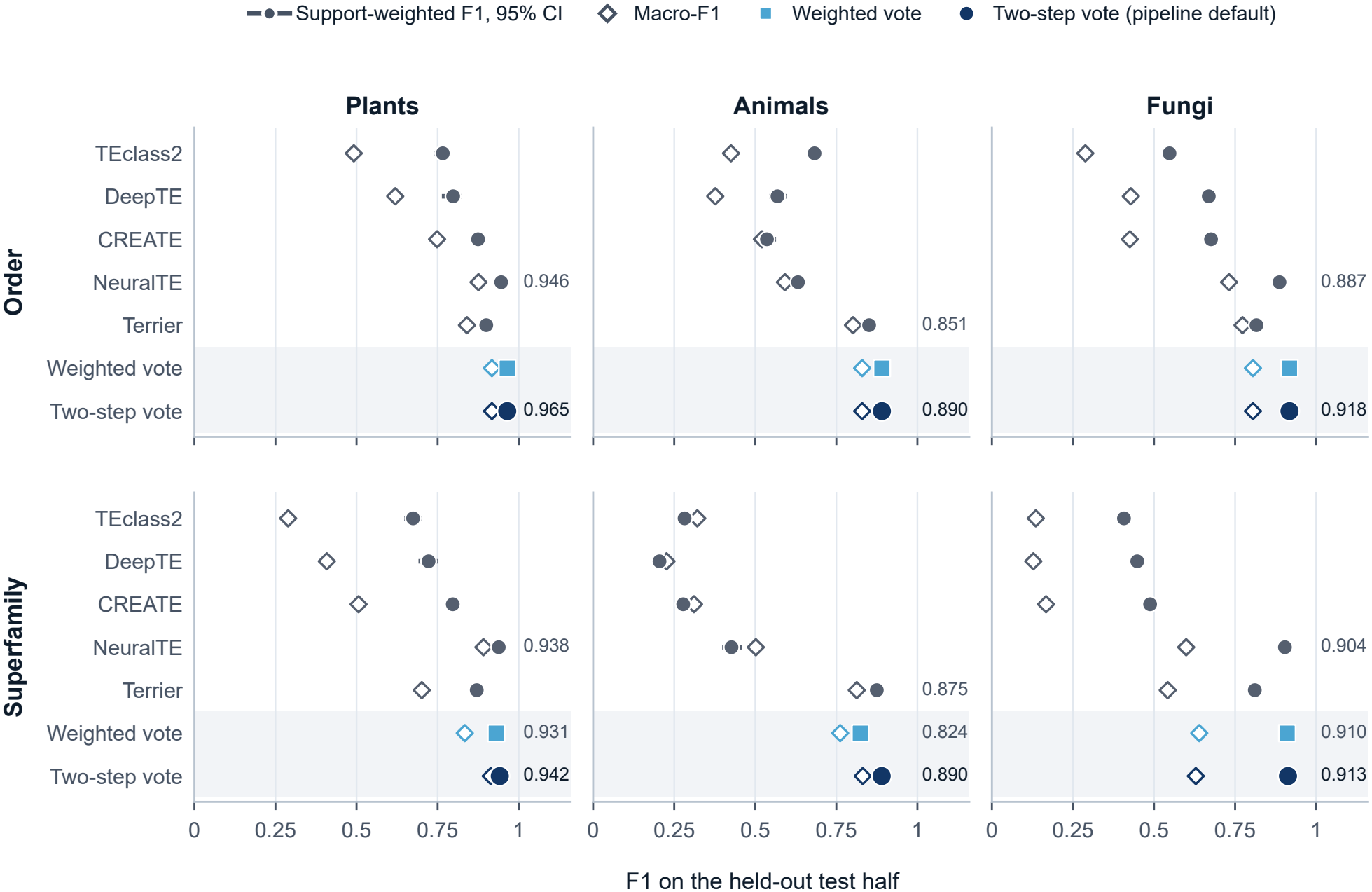
Classifier-only benchmark on leakage-controlled test halves (PanTEon v1.5.1; for fungi also MycoMobilome v1.1), at the order level (top) and the superfamily level (bottom; only test consensi whose truth names a superfamily: 4,862 plant, 9,553 animal and 16,128 fungal consensi). Filled markers show the support-weighted F1, the tuning objective, with its 95% cluster-bootstrap confidence interval; open diamonds show the macro-F1 of the same configuration. The weighted vote chooses order and superfamily in one vote; the two-step vote, the pipeline default, uses the weighted vote for the order and a second vote for the superfamily, so the two coincide at the order level. Values are given for the best single classifier and the ensemble votes. **Alt text:** Six dot plots compare five classifiers and two ensemble votes. Columns show plants, animals and fungi. Rows show order and superfamily. Filled markers show support-weighted F1 with 95% confidence intervals, and open diamonds show macro-F1. The two votes coincide at order level. The two-step vote has the highest support-weighted superfamily F1 in all three kingdoms, with the largest gap between its weighted and macro scores in fungi.

Across the held-out libraries, between 0 (*C. reinhardtii*) and 374 (zebrafish) consensi remained unclassified after curation and domain-based labelling and were passed to the ensemble. The decision to restrict relabelling to DNA transposons and Helitrons was made during development: in earlier development runs, assignments to these orders mostly agreed with the reference (Helitron F1 increased from 0 to 0.74 in *S. linicola* in one such run), whereas assignments of the same consensi to LTR retrotransposons fell outside the reference LTR annotations and lowered LTR F1 by 0.03–0.04 on the fungal genomes.

In *C. briggsae*, 89 of 307 curated consensi were passed to the ensemble. After ensemble classification, hits to these 89 consensi covered 7.287 Mb, or 34.1% of all masked bases. The ensemble relabelled 50 of them, 47 as DNA transposons and three as Helitrons. Hits to these 50 consensi covered 5.872 Mb (27.5% of all masked bases). With the ensemble, classified TE coverage increased from 14.083 to 19.341 Mb, while total masked coverage changed only slightly, from 21.385 to 21.355 Mb. TIR F1 increased from 0.7327 to 0.7821 and Helitron F1 from 0.1667 to 0.5894. LTR F1 remained at 0.6963 and non-LTR F1 fell slightly from 0.6878 to 0.6863. Harmonised all-repeat F1 changed from 0.8326 to 0.8321 (Table S8).

### Held-out genomes

On the nine held-out genomes, *TEAnnotate* with TEtrimmer achieved a higher harmonised all-repeat F1 than any standalone tool on four (*C. briggsae*, *B. hordei*, zebrafish and *Ectocarpus* sp. 7) and recovered the most perfect reference families on five (maize, *C. reinhardtii*, *C. briggsae*, *B. hordei* and *Ectocarpus* sp. 7) and as many as HiTE on zebra finch (Table 3, Fig. 2). Without TEtrimmer, it also outperformed the standalone tools on the same four genomes, equalled Earl Grey on mouse to three decimal places, and recovered more perfect families than any standalone tool on six. The largest improvements over standalone tools were on *C. briggsae* (F1 0.832 against 0.771 for Earl Grey, Fig. 2C; 100 against 74 perfect families) and *B. hordei* (196 against 170 perfect families). On these two genomes, TEtrimmer curation increased the number of perfect families (100 against 87 and 196 against 161, respectively) and, on *C. briggsae*, also F1 (0.832 against 0.805), although the *B. hordei* reference was curated by the developers of TEtrimmer and may favour it. On zebrafish, *TEAnnotate* had the highest F1 (0.899 against 0.889 for Earl Grey), but HiTE recovered more perfect families (759 against 688 without and 560 with TEtrimmer); on mouse, the library without TEtrimmer matched Earl Grey to three decimal places (F1 = 0.838 for both) and recovered the most perfect families (105, against 102 for HiTE and 62 for Earl Grey). For *Ectocarpus* sp. 7, a brown alga analysed through the default animal route because it belongs to neither plants nor fungi, the library without TEtrimmer performed best on both measures (0.887 and 110 families).

**Table 3:** Library accuracy on the held-out genomes: harmonised all-repeat F1 / number of perfectly recovered reference families. Each listed configuration was scored once. For maize, version v13 of the library-construction workflow was used, with MMseqs2-based deduplication and, in the configuration with curation, TEtrimmer run in separate chunks. The other held-out library runs used v10. HELIANO was run only on the genomes analysed through the plant route. The best values for each genome are shown in bold.

| Method | *C. reinhardtii* | *Z. mays* | *C. briggsae* | *B. hordei* | *Ectocarpus* sp. 7 |
|---|---|---|---|---|---|
| Reference records | 322 | 1,477 | 233 | 353 | 628 |
| *TEAnnotate* | 0.719 / 74 | 0.957 / **339** | **0.832** / **100** | **0.973** / **196** | 0.881 / 105 |
| *TEAnnotate*, no TEtrimmer | 0.727 / **77** | 0.953 / 269 | 0.805 / 87 | **0.973** / 161 | **0.887** / **110** |
| Earl Grey | **0.771** / 39 | 0.964 / 90 | 0.771 / 74 | 0.969 / 170 | 0.878 / 101 |
| HiTE | 0.686 / 62 | **0.970** / 254 | 0.742 / 58 | 0.962 / 68 | 0.748 / 67 |
| EDTA | 0.697 / 42 | 0.953 / 155 | 0.696 / 9 | 0.969 / 22 | 0.790 / 21 |
| HELIANO | 0.003 / 0 | 0.950 / 1 | – | – | – |
|  | *G. gallus* | *T. guttata* | *M. musculus* | *D. rerio* |  |
| Reference records | 232 | 416 | 1,243 | 1,740 |  |
| *TEAnnotate* | 0.852 / 17 | 0.795 / 29 | 0.834 / 91 | **0.899** / 560 |  |
| *TEAnnotate*, no TEtrimmer | 0.834 / 18 | 0.793 / **32** | **0.838** / **105** | 0.898 / 688 |  |
| Earl Grey | 0.832 / 14 | 0.781 / 24 | **0.838** / 62 | 0.889 / 332 |  |
| HiTE | **0.910** / **21** | **0.834** / 29 | 0.821 / 102 | 0.863 / **759** |  |
| EDTA | 0.803 / 11 | 0.749 / 9 | 0.832 / 28 | 0.878 / 402 |  |

HiTE was the most accurate method on both bird genomes (F1 0.910 against 0.852 for *TEAnnotate* on chicken, 0.834 against 0.795 on zebra finch). The difference was due to lower precision rather than sensitivity: on chicken, *TEAnnotate* annotated more of the reference than HiTE (sensitivity 0.94 against 0.85) but with lower precision (0.78 against 0.98), as did Earl Grey (0.73), and the largest difference in class-specific F1 was in non-LTR retrotransposons (F1 0.81 against 0.93). The bird RepBase libraries contain 232 and 416 records, respectively. Some of the excess masking could reflect repeats absent from these libraries. We did not validate those regions independently. On *C. reinhardtii*, analysed through the plant route, Earl Grey had a higher F1 than *TEAnnotate* (0.771 against 0.719) while recovering approximately half as many perfect families (39 against 74); here *TEAnnotate* achieved higher precision (0.92 against 0.73) but recovered much less of the reference (sensitivity 0.59 against 0.82). This is the only genome on which the evidence gate removed most of the deduplicated library (above), which suggests that its copy-number thresholds were too strict for this genome. Because this was a held-out genome, we did not change them. All methods annotated LTR retrotransposons poorly on this genome (F1 *≤*0.40). Across the nine held-out genomes, the largest shortfall in harmonised all-repeat F1 relative to the best method on each genome was 0.058 for *TEAnnotate* with TEtrimmer and 0.077 without it, compared with 0.079 for Earl Grey, 0.136 for EDTA and 0.139 for HiTE.

On maize, HiTE had the highest harmonised all-repeat F1 (0.970), followed by Earl Grey (0.964) and *TEAnnotate* with TEtrimmer (0.957). Without TEtrimmer, *TEAnnotate* scored 0.953. Curation raised precision from 0.915 to 0.922 at nearly unchanged sensitivity (0.995 in both configurations), reduced the library from 20,908 to 13,508 consensi, and increased the number of perfect families from 269 to 339 out of 1,477 (HiTE: 254). The number of reference families recovered at any level fell from 940 to 874. The HELIANO results illustrate the difference between repeat overlap and TE order classification accuracy. Its library contained 7,213 Helitron-labelled records and masked 1.90 Gb (87% of the assembly). Its harmonised all-repeat F1 was 0.9505, while its Helitron F1 was 0.0058 (precision 0.0029, sensitivity 0.992). The mask overlapped nearly all reference Helitron bases, but the vast majority of bases it labelled as Helitron fell outside the reference Helitron intervals. Table S7 gives both all-repeat scores and the full family counts for all six methods.

### Computational cost

For each of the 14 genomes with a complete Nextflow execution record, discovery accounted for most of the computing time: 51% (rice) to 96% (*C. reinhardtii*) of the combined CPU-hours for discovery and library stages, which ranged from 28 CPU-hours on *C. briggsae* to 2,275 on mouse (Fig. 4A). Earl Grey was the most computationally expensive tool in the animal and fungal routes, requiring from 14 CPU-hours on *C. briggsae* to 1,445 on mouse, where it ran for 71 h. EDTA was the most expensive tool in the plant route (109 CPU-hours on *A. thaliana*, 491 on rice and 462 on *C. reinhardtii*); HiTE needed 2 to 511 CPU-hours. Among the library stages, deduplication, the evidence gate, post-processing and classification together needed at most 95 CPU-hours (rice, mostly CD-HIT-EST), whereas TEtrimmer needed 7 to 641 CPU-hours, accounting for 4–42% of the total, and up to 37 h of wall-clock time (zebrafish). Summing the runtime of the slowest discovery tool and the subsequent library stages gave a total of 2.4 to 26 h for genomes smaller than 0.2 Gb, 65 h for rice and 2.4 (zebra finch) to 4.9 days (chicken) for the vertebrates. These estimates exclude masking, which took 13 h on zebrafish and 16 h on mouse in the frozen discovery runs.

**Figure 4:**
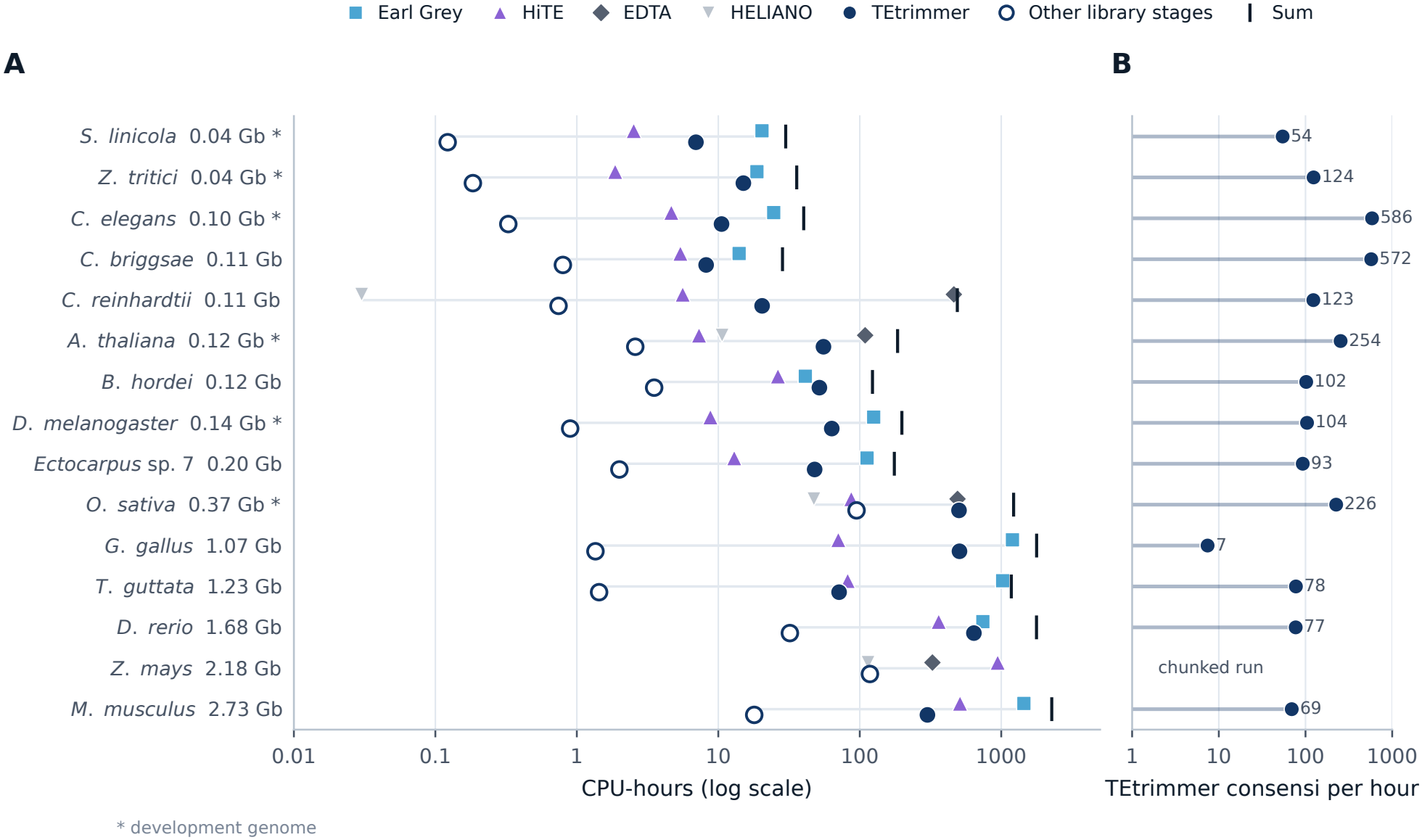
Computational cost, genomes ordered by assembly size. (A) CPU-hours measured by Nextflow (wall-clock time multiplied by CPU utilisation) for each discovery tool of the route (above each line), TEtrimmer and all other library stages together (below); the vertical tick marks their sum. Masking is not included. Asterisks mark train genomes, for which discovery tools were run alone with their pipeline CPU allocation. (B) TEtrimmer throughput: gated consensi curated per wall-clock hour of the TEtrimmer task. For *Z. mays*, panel A shows discovery and the other library stages. The separate chunked TEtrimmer run is omitted from the cost and throughput panels, and the maize total is omitted. **Alt text:** Genomes are ordered by assembly size. Panel A plots CPU-hours on a logarithmic scale for discovery tools, TEtrimmer and the other library stages, with a tick marking their total. Panel B shows how many consensi TEtrimmer curated per hour, ranging from 7 in chicken to 586 in *C. elegans*. Maize was curated in chunks, so its TEtrimmer cost, throughput and total CPU-hours are omitted.

TEtrimmer’s throughput, unlike that of the other stages, varied by almost two orders of magnitude between runs (Fig. 4B): from 586 consensi passing the evidence gate per hour on *C. elegans* and 226 on rice to 69–78 on mouse, zebrafish and zebra finch and 7 on chicken, although the chicken and zebra finch genomes are of similar size. When processing the rice library used for MMseqs2 validation, it curated only 3,166 of 5,014 consensi (about 44 per hour) within the 72-h task limit. The TEtrimmer developers report runs of less than 6 h on 48 CPU cores for four genomes, the longest about 5 h on an EDTA library [11], whereas the same tool took 37 h for 2,850 zebrafish consensi in our benchmark. We traced most of this difference to the domain search that TEtrimmer runs for every consensus: it reads the whole Pfam database once for every open reading frame, and the shared parallel file system of our cluster served these reads from the network rather than from a local cache. On 40 rice consensi with 16 parallel workers, TEtrimmer took 5.7 h with the Pfam database on the shared file system and 0.8 h with a copy on node-local storage, whereas also moving the genome, the BLAST database and the output to local storage did not further reduce runtime. Because concurrent TEtrimmer runs competed for the same file system, throughput fell further when runs overlapped: on chicken, TEtrimmer took 7.7 h in an earlier run with identical input and 36.2 h when it overlapped the zebrafish run, and the slow rice run overlapped another rice TEtrimmer run for 67 of its 72 h.

Because TEtrimmer’s computational cost scales with the number of consensi passing the evidence gate, it became the bottleneck on maize, where the gate retained 20,908 of 26,298 deduplicated consensi. At the throughput we observed, TEtrimmer could not have finished within the pipeline’s 72-h task limit. For this benchmark, we therefore ran it in chunks outside the pipeline and passed the merged result back to the pipeline’s post-processing stage. On maize, HiTE was the most computationally expensive discovery tool (944 CPU-hours), and post-processing the merged TEtrimmer output took 4.2 h and had a peak resident memory usage of 4.0 GiB according to Slurm accounting (Figure 4).

Across all 15 genomes, harmonised all-repeat F1 differed by at most 0.027 between the curated and uncurated configurations, making the uncurated workflow a practical choice when time is a priority. On a busy shared cluster, the pipeline completed the analysis of *C. elegans* in 4.2 h within a single 32-CPU allocation, whereas the analysis with each task submitted as a separate scheduler job did not finish within 48 h because of time spent in the queue. For several tasks, the archived Nextflow records reported memory usage only for the launch wrapper. Comparable peak memory usage across stages could therefore only be assessed where scheduler accounting data were available.

## Discussion

No single discovery tool was the most accurate on every genome. HiTE performed best on maize, the bird genomes and *S. linicola*, and Earl Grey on *C. reinhardtii*. However, each tool performed considerably worse than the best method on some genomes: HiTE by 0.139 in F1 on *Ectocarpus* sp. 7, EDTA by 0.136 on *C. briggsae* and by 0.362 on *S. linicola*, and Earl Grey by 0.079 on chicken. Both *TEAnnotate* configurations had a smaller maximum shortfall in harmonised all-repeat F1 than any standalone tool evaluated on all nine held-out genomes. This consistency makes *TEAnnotate* a practical choice for annotating a new genome when its repeat composition is poorly characterised and the best discovery tool is difficult to predict in advance. The same holds for classification, where the best single classifier differed between kingdoms (NeuralTE for plants and fungi, Terrier for animals) and the tuned two-step vote showed better agreement with the benchmark labels than each of them, consistent with the gains from ensembles reported by PanTEon [18].

Our evaluation of individual library-construction steps demonstrated that the benefits of *TEAnnotate* are not limited to combining complementary discovery tools. Conventional sequence-based deduplication resulted in the loss of complete TE family models, whereas class-aware deduplication increased TE-group macro-F1 on all six development genomes and the number of perfectly recovered reference families on five train genomes. Evidence-based filtering further improved macro-F1 in five genomes, although at the cost of losing some reference families, particularly TIR elements and Helitrons. These results highlight the importance of preserving classification information when merging TE libraries and the trade-off between removing unsupported consensi and retaining genuine TE families.

Automated curation rarely improved annotation accuracy. TEtrimmer reduced library sizes by 16–39%, which makes them easier to inspect, but it changed F1 by more than 0.01 on only four of 15 genomes, with an increase on three, and it lowered the number of perfectly recovered families on ten, in part by reducing the recovery of some families from perfect to good. Its largest gain in complete families was on maize, with smaller gains on *C. briggsae* and on *B. hordei*, whose reference was curated by the developers of TEtrimmer. It was also the most computationally expensive and least predictable library stage. Given the computational cost of curation and its small effect on harmonised all-repeat F1 for most genomes, *TEAnnotate* now skips TEtrimmer by default. Users can enable curation when they want a smaller consensus library for manual review. Neither configuration was consistently better, and determining which configuration performs better for a given genome would require a reference annotation that a new genome lacks.

Several limitations should be considered when interpreting these results. Our accuracy scores measure agreement with reference annotations obtained by masking each genome with a curated library, rather than agreement with independently verified insertions. Moreover, both annotations were generated using the same masking tool and may therefore share systematic errors. The curated rice and maize references were also used in the EDTA study [5], and the *B. hordei* reference was curated by the group that developed TEtrimmer [11, 37]. These relationships may favour particular methods. Small reference libraries, such as those of the birds and *S. linicola* make precision hard to interpret, because repeats absent from the reference count as false positives. Furthermore, lib-test.py discards reference annotations with unrecognised labels, which our harmonised score only partly corrects. Helitron and TIR annotation remained weak and unstable on genomes with few reference families. The filters were tuned on two genomes per kingdom, and on *C. reinhardtii* the evidence gate removed two thirds of the library, which suggests that its thresholds are not suitable for all genomes. The classifier benchmark measures agreement with automatically or computationally curated labels, and because its leakage filter removed 70% of the animal PanTEon consensi, it measures performance on consensi without close matches in RepBase and Dfam, which may differ from performance on well-studied lineages. Furthermore, the classifier benchmark included protein-supported consensi, whereas within *TEAnnotate* the ensemble is applied to consensi that remain unclassified after domain-based labelling. The benchmark covered a broader range of TE orders than the default workflow, which accepts ensemble assignments only to DNA transposons and Helitrons. The benchmark results may therefore overestimate classification performance on the sequences encountered by the ensemble within the pipeline. Finally, curation with TEtrimmer was the least predictable stage in terms of runtime, mostly because its domain search reads the Pfam database from storage for every open reading frame, which is slow on shared parallel file systems. Processing large libraries may therefore require either chunked execution or skipping TEtrimmer. Users can select consensi for manual review based on the evidence supporting their retention, the discovery tools that identified them, or changes to their classification. The harmonised scoring and family-level evaluation we used are independent of the pipeline and could serve as a common benchmark for new discovery or curation tools across kingdoms. In the classifier benchmark, kingdom-specific voting schemes assigned TE orders in better agreement with the benchmark labels than any of the five individual classifiers. In our view, classifier developers should report results on such cluster-separated, leakage-filtered test sets. As TE libraries are produced for many more genomes, a standardised pipeline with recorded provenance would also improve the comparability of TE libraries across species, facilitating comparative studies of TE content across lineages.

In one reproducible run, *TEAnnotate* produces for each genome a library comparable in accuracy to that produced by the best available tool and records the evidence, provenance and relabelling history of every consensus. Future work will extend the evaluation to further lineages, including more plants and fungi with curated references, and evaluate genome-specific filtering thresholds.

## Availability of source code and requirements

Project name: *TEAnnotate*. Project home page: https://github.com/lesidon/TEAnnotate. The source code for the public version of TEAnnotate described in this article is available at GitHub commit 32baa60. Operating system: Linux. Programming languages: Nextflow DSL2, Python, R and Bash. Other requirements: Nextflow 24.04.0 or higher, Conda or Mamba (for steps without a container image), and a container engine (Apptainer/Singularity, recommended for clusters, Docker or Podman). When using Conda alone, HiTE must be skipped. License: MIT. Benchmarking results and materials: https://doi.org/10.5281/zenodo.24589692

## Data availability

Genome assemblies are available from NCBI under the accessions in Table 1. Table S9 links to the public reference library sources, including their published supplements, EDTA, FlyBase and Dfam. The RepBase-derived libraries require access to RepBase 29.10 [44]. The supporting materials comprise the TE libraries, scoring tables, classifier benchmark sets and splits, figure and table scripts, benchmark code snapshots and maize-specific wrapper and chunking scripts. Benchmark repository: https://github.com/lesidon/TEAnnotate_benchmark.

## Supplementary material

The supplementary PDF contains Tables S1–S9 and Figures S1–S2. The reference library manifest accompanies Table S9 as a tab-separated file.

## Declarations

## List of abbreviations

CI: confidence interval
CPU: central processing unit
LINE: long interspersed nuclear element
LTR: long terminal repeat
RIP: repeat-induced point mutation
SINE: short interspersed nuclear element
TE: transposable element
TIR: terminal inverted repeat

## Ethical approval

Not applicable.

## Consent for publication

Not applicable.

## Authors’ contributions

Leonid Sidorov: Methodology, Software, Investigation, Formal analysis, Data curation, Visualization, Writing - original draft, Writing – review & editing, Conceptualization. Ekaterina Khrameeva: Supervision, Writing - review & editing, Conceptualization.

## Acknowledgements

We acknowledge the use of the Skoltech Zhores high-performance computing cluster. AI-assisted tools (OpenAI Codex) were used for manuscript language editing and code preparation. Both authors take responsibility for the manuscript, the benchmark code and the interpretation of the results.

