## Supplementary Tables and Figures for "*TEAnnotate*: a standardized workflow for automated discovery, curation, and classification of eukaryotic transposable elements"

**Table S1:** Software, models and databases used across the benchmark runs. The MMseqs2 deduplication path was used for maize in v13. Every run also records the versions it used in its `pipeline_info` directory. Classifiers that are cloned at run time are pinned to a commit.

| Stage | Tool or resource | Version |
| --- | --- | --- |
| Workflow | Nextflow | 24.10.6 |
| Quality control | seqkit | 2.8.0 |
| Discovery | Earl Grey (with RepeatModeler2) | 7.2.6 |
| | HiTE | 3.3.3 |
| | EDTA | 2.3.0 |
| | HELIANO | 1.3.1 |
| Deduplication | CD-HIT-EST | 4.8.1 |
| | MMseqs2 | 18.8cc5c |
| Evidence gate | TEsorter | 1.5.1 (BioContainers build `pyhdfd78af_0`) |
| | REXdb (`rexdb`) | Viridiplantae v4.0 + Metazoa v3.1 |
| | HMMER, Pfam-A (TE subset) | 3.4, 38.2 |
| Curation | TEtrimmer | 1.7.2 |
| Classification | TEclass2 | commit 612470e |
| | DeepTE | commit 1f76ff9 |
| | CREATE | commit 4f686b6 |
| | NeuralTE | commit 18e99a9 |
| | Terrier (`bio-terrier`) | 0.4.0 |
| Masking | RepeatMasker | 4.1.7-p1 (Dfam TE Tools container 1.89.2) |
| | RMBlast | 2.14.1+ |
| Fungal reports | Starfish | 1.1.0 |

**Table S2:** Settings of the two-step vote (pipeline defaults), tuned on the training halves of the classifier benchmark for support-weighted F1. Each cell gives the weight of a classifier in that step; – means that the classifier does not vote. In the order step, the winning order must carry at least the stated fraction of the summed weight of the voting classifiers and be called by at least the stated number of them; otherwise the consensus stays unknown. In the superfamily step, only classifiers that called the winning order vote, and the top superfamily must carry at least the stated fraction of their weight (plurality: no minimum; ties abstain). TEclass2, CREATE and Terrier abstain when their top-class probability is below 0.7. By default a vote may relabel a consensus only as a DNA transposon or a Helitron.

| Kingdom, step | TEclass2 | DeepTE | CREATE | NeuralTE | Terrier | Min. fraction | Min. classifiers |
| --- | --- | --- | --- | --- | --- | --- | --- |
| Plants, order | 1.5 | – | 1 | 2 | 2 | 0.3 | 1 |
| Plants, superfamily | 1 | – | 1 | 3 | 1 | 0.5 | – |
| Animals, order | 1.5 | – | – | 1 | 2 | 0.3 | 1 |
| Animals, superfamily | – | – | – | 1 | 2 | 0.5 | – |
| Fungi, order | – | – | 1 | 1.5 | 2 | 0.3 | 1 |
| Fungi, superfamily | – | – | – | 2 | 1 | plurality | – |

**Table S3:** Copy-number thresholds of the evidence gate, re-checked on the final development version without TEtrimmer. A consensus without a TE domain or support from another tool is kept if it has at least the stated number of full-length copies ($\geq 75\%$ identity over $\geq 90\%$ of the consensus) or of partial copies ($\geq 70\%$ identity over $\geq 50\%$ of it). Values are harmonised all-repeat F1 / perfectly recovered reference families; – marks variants not run.

| Full-length | Partial | *A. thaliana* | *O. sativa* | *D. melanogaster* | *C. elegans* | *Z. tritici* | *S. linicola* |
| --- | --- | --- | --- | --- | --- | --- | --- |
| 1 | 0 | 0.801 / 188 | 0.907 / 648 | 0.902 / 51 | 0.740 / 76 | 0.918 / 39 | – |
| 1 | 5 | 0.801 / 188 | 0.908 / 649 | 0.902 / 51 | 0.738 / 76 | 0.921 / 39 | – |
| 1 | 10 | 0.801 / 188 | 0.907 / 648 | 0.902 / 51 | 0.741 / 76 | 0.918 / 39 | – |
| 2 | 0 | 0.844 / 187 | 0.925 / 627 | 0.910 / 50 | 0.755 / 76 | 0.915 / 39 | 0.889 / 14 |
| 2 | 5 (default) | 0.844 / 188 | 0.925 / 635 | 0.907 / 50 | 0.753 / 76 | 0.919 / 39 | 0.892 / 14 |
| 2 | 10 | 0.845 / 187 | 0.926 / 630 | 0.910 / 50 | 0.761 / 76 | 0.915 / 39 | 0.898 / 14 |
| 3 | 0 | 0.846 / 166 | 0.927 / 576 | 0.913 / 50 | 0.752 / 71 | 0.912 / 34 | 0.890 / 14 |
| 3 | 5 | 0.846 / 169 | 0.927 / 594 | 0.908 / 50 | 0.753 / 72 | 0.919 / 36 | 0.892 / 14 |
| 3 | 10 | 0.847 / 167 | 0.928 / 580 | 0.912 / 50 | 0.758 / 72 | 0.912 / 34 | 0.899 / 14 |

**Table S4:** Cluster-separated split of the classifier benchmark. Consensi without matches to RepBase 29.10 or curated Dfam 3.8 were clustered with MMseqs2 at 50% identity and 50% coverage, and whole clusters were assigned to the training or the test half; consensi matching any Dfam 3.7 family were then removed from both halves. Counts are after both filters.

| Kingdom | Source | Training consensi | Test consensi | Training clusters | Test clusters |
| --- | --- | --- | --- | --- | --- |
| Plants | PanTEon v1.5.1 | 4,781 | 4,907 | 2,622 | 2,635 |
| Animals | PanTEon v1.5.1 | 9,629 | 10,366 | 5,901 | 5,908 |
| Fungi | MycoMobilome v1.1 | 17,002 | 17,109 | 13,120 | 13,228 |
| | PanTEon v1.5.1 | 1,395 | 1,535 | 641 | 672 |
| | all | 18,397 | 18,644 | 13,452 | 13,557 |

**Table S5:** Library size, TE-group macro F1 and reference-family recovery across the six development genomes. In the final row for each genome, the value before the slash is for the library without TEtrimmer and the value after the slash is for the library with TEtrimmer curation and post-processing. Both libraries underwent ensemble classification. Library size is the number of consensus sequences. Macro F1 is the unweighted mean of the base-level masking F1 scores for LTR, non-LTR, TIR (including MITEs) and Helitron elements. Each reference family is counted once in one of four mutually exclusive recovery categories.

| | | | Reference-family recovery (counts) | | | |
|---|---|---|---|---|---|---|
| Library stage | Consensi | Macro F1 | Perfect | Good | Present only | Not found |
| *Arabidopsis thaliana* (505 reference families) | | | | | | |
| 0. Raw concatenation | 1,374 | 0.661 | 212 | 22 | 56 | 215 |
| 1. Conventional CD-HIT-EST deduplication | 938 | 0.643 | 177 | 37 | 72 | 219 |
| 2. Class-aware deduplication | 1,006 | 0.682 | 183 | 34 | 69 | 219 |
| 3. Evidence-based filtering | 651 | 0.738 | 183 | 25 | 65 | 232 |
| 4. No TEtrimmer / TEtrimmer<br>both with ensemble classification | 651/521 | 0.738/0.764 | 183/172 | 25/42 | 65/46 | 232/245 |
| *Oryza sativa* (2,627 reference families) | | | | | | |
| 0. Raw concatenation | 11,168 | 0.633 | 824 | 221 | 574 | 1,008 |
| 1. Conventional CD-HIT-EST deduplication | 8,716 | 0.591 | 607 | 288 | 710 | 1,022 |
| 2. Class-aware deduplication | 9,301 | 0.683 | 652 | 248 | 692 | 1,035 |
| 3. Evidence-based filtering | 4,723 | 0.725 | 635 | 162 | 533 | 1,297 |
| 4. No TEtrimmer / TEtrimmer<br>both with ensemble classification | 4,723/2,955 | 0.725/0.721 | 635/626 | 162/205 | 533/357 | 1,297/1,439 |
| *Drosophila melanogaster* (127 reference families) | | | | | | |
| 0. Raw concatenation | 674 | 0.615 | 63 | 14 | 18 | 32 |
| 1. Conventional CD-HIT-EST deduplication | 329 | 0.597 | 52 | 19 | 23 | 33 |
| 2. Class-aware deduplication | 349 | 0.609 | 52 | 18 | 24 | 33 |
| 3. Evidence-based filtering | 289 | 0.612 | 51 | 17 | 23 | 36 |
| 4. No TEtrimmer / TEtrimmer<br>both with ensemble classification | 289/211 | 0.781/0.583 | 51/48 | 17/14 | 23/19 | 36/46 |
| *Caenorhabditis elegans* (187 reference families) | | | | | | |
| 0. Raw concatenation | 528 | 0.681 | 90 | 9 | 25 | 63 |
| 1. Conventional CD-HIT-EST deduplication | 386 | 0.654 | 76 | 18 | 29 | 64 |
| 2. Class-aware deduplication | 390 | 0.724 | 77 | 17 | 28 | 65 |
| 3. Evidence-based filtering | 305 | 0.748 | 76 | 15 | 20 | 76 |
| 4. No TEtrimmer / TEtrimmer<br>both with ensemble classification | 305/239 | 0.754/0.740 | 76/79 | 15/6 | 20/19 | 76/83 |
| *Zymoseptoria tritici* (324 reference families) | | | | | | |
| 0. Raw concatenation | 221 | 0.550 | 41 | 7 | 29 | 247 |
| 1. Conventional CD-HIT-EST deduplication | 152 | 0.465 | 37 | 8 | 30 | 249 |
| 2. Class-aware deduplication | 162 | 0.566 | 39 | 6 | 29 | 250 |
| 3. Evidence-based filtering | 147 | 0.570 | 39 | 5 | 28 | 252 |
| 4. No TEtrimmer / TEtrimmer<br>both with ensemble classification | 147/104 | 0.574/0.561 | 39/36 | 5/5 | 28/23 | 252/260 |
| *Septoria linicola* (43 reference families) | | | | | | |
| 0. Raw concatenation | 84 | 0.330 | 17 | 4 | 2 | 20 |
| 1. Conventional CD-HIT-EST deduplication | 49 | 0.306 | 13 | 6 | 3 | 21 |
| 2. Class-aware deduplication | 50 | 0.336 | 14 | 5 | 3 | 21 |
| 3. Evidence-based filtering | 49 | 0.336 | 14 | 5 | 3 | 21 |
| 4. No TEtrimmer / TEtrimmer<br>both with ensemble classification | 49/38 | 0.336/0.319 | 14/15 | 5/2 | 3/1 | 21/25 |

**Table S6:** Paired cluster-bootstrap comparison of the two-step vote with the best single classifier on the test halves. Support-weighted F1 of both methods, their difference, and its 95% confidence interval from 2,000 resamplings of whole clusters in which both methods were scored on the same resampled consensi. Superfamily rows use only test consensi whose truth names a superfamily. Four animal and two fungal test consensi without classifier output are not counted.

| Kingdom | Level | Consensi | Clusters | Best single | Vote F1 | Single F1 | Difference | 95% CI |
|---|---|---:|---:|---|:---:|:---:|:---:|:---:|
| Plants | order | 4,907 | 2,635 | NeuralTE | 0.965 | 0.946 | 0.019 | 0.013–0.024 |
| Plants | superfamily | 4,862 | 2,599 | NeuralTE | 0.942 | 0.938 | 0.003 | −0.0008–0.007 |
| Animals | order | 10,362 | 5,905 | Terrier | 0.890 | 0.851 | 0.039 | 0.034–0.046 |
| Animals | superfamily | 9,553 | 5,464 | Terrier | 0.890 | 0.875 | 0.015 | 0.010–0.021 |
| Fungi | order | 18,642 | 13,555 | NeuralTE | 0.918 | 0.887 | 0.031 | 0.027–0.035 |
| Fungi | superfamily | 16,128 | 11,589 | NeuralTE | 0.913 | 0.904 | 0.009 | 0.007–0.012 |

**Table S7:** Base-level and family-level accuracy on maize (*Zea mays*). Default F1 is the overall `any` score of EDTA's `lib-test.py`. Harmonised F1 uses `any_dontcare`. The family counts partition the 1,477 curated reference families into four mutually exclusive categories. Library size is the number of consensi in each method's library. The Helitron-specific F1 of HELIANO was 0.0058. All-repeat F1 pools all reference orders.

| Method | Default F1 | Harm. F1 | Library size | Perfect | Good | Present only | Not found |
|---|---:|---:|---:|---:|---:|---:|---:|
| *TEAnnotate* | 0.9460 | 0.9571 | 13,508 | 339 | 110 | 425 | 603 |
| *TEAnnotate*, no TEtrimmer | 0.9419 | 0.9531 | 20,908 | 269 | 119 | 552 | 537 |
| Earl Grey | 0.9527 | 0.9640 | 956 | 90 | 50 | 165 | 1,172 |
| HiTE | 0.9695 | 0.9696 | 5,394 | 254 | 73 | 382 | 768 |
| EDTA | 0.9416 | 0.9529 | 17,068 | 155 | 103 | 490 | 729 |
| HELIANO | 0.9403 | 0.9505 | 7,213 | 1 | 188 | 364 | 924 |

**Table S8:** Effect of ensemble relabelling on the held-out *C. briggsae* annotation. Both libraries contain the same 307 consensus sequences. The ensemble considered 89 consensi and relabelled 50. Base counts are unions of intervals within each row, so categories may overlap. Per-order F1 uses harmonised labels and all-repeat F1 uses `any_dontcare`. The reference scoring mask contains 838,957 LINE bases and zero SINE bases, so LINE and non-LTR scores coincide. The reference FASTA contains three SINE-labelled records. Changes are calculated before rounding.

| Metric | Ensemble off | Ensemble on | Change (on − off) |
|---|---:|---:|---:|
| Total masked bases | 21,384,997 | 21,354,962 | −30,035 |
| Bases masked by classified TEs | 14,083,208 | 19,341,164 | +5,257,956 |
| Bases masked as unknown without a classified TE hit | 7,301,789 | 2,013,798 | −5,287,991 |
| Bases masked by the 89 consensi sent to the vote | 7,291,614 | 7,287,460 | −4,154 |
| Bases masked by the 50 relabelled consensi | 5,850,178 | 5,871,780 | +21,602 |
| LTR F1 | 0.6963 | 0.6963 | 0.0000 |
| Non-LTR F1 (LINE) | 0.6878 | 0.6863 | −0.0015 |
| TIR F1 | 0.7327 | 0.7821 | +0.0494 |
| Helitron F1 | 0.1667 | 0.5894 | +0.4227 |
| Harmonised all-repeat F1 | 0.8326 | 0.8321 | −0.0005 |

**Table S9:** Reference library sources and SHA-256 checksums for the scoring FASTAs in Table 1. Counts are based on the FASTA header classes. TE-labelled includes DNA, DNAauto, DNAnona, LTR, LINE, SINE, PLE, RC, MITE and Retroposon. Unclassified includes `Unknown`, `repeat` and `Other`. The Other column includes tandem and low-complexity repeats, structural RNAs and the six rice records labelled `Evirus`. Read the two checksum lines in each row as a single 64-character string.

| Species | Source file or database extract | TE | Unclass. | Other | SHA-256 |
| --- | --- | ---: | ---: | ---: | --- |
| *A. thaliana* | `athrep.updated.nonredun.fasta` (EDTA snapshot) | 484 | 4 | 17 | `16a2f676dc2ba8dbae08456561327e66`<br>`2a0e424997a2bca2cc80c14ed3c3621e` |
| *O. sativa* | `rice7.0.0.liban` (EDTA snapshot) | 2,619 | 0 | 8 | `bb470806821d8ba990fc0e89ae61cba2`<br>`341dcde7cc72cfbcd264a1adf6abef2b` |
| *D. melanogaster* | `D_mel_transposon_sequence_set_v10.2.fa` (FlyBase) | 127 | 0 | 0 | `8f06ef5d5010f9caa08938d4b62e8d8f`<br>`11cdba821765e274c9c13df68c88612d` |
| *C. elegans* | RepBase 29.10 extract, taxid 6239 | 154 | 15 | 18 | `d7c9e1708213cba20455c559cf50f324`<br>`84abab0a66366dfd48b10bc3db58e16c` |
| *Z. tritici* | Dfam 4.0, taxid 1047171 (29 July 2026); Baril and Croll library | 185 | 139 | 0 | `d561fa0c5b37ac24986a07873bbf4069`<br>`3def2b60a5186cffa857b5bd6710a3aa` |
| *S. linicola* | Dfam 4.0, taxid 215465; Simon library, strains SE14017 and SE15195 | 38 | 5 | 0 | `57b45e28ec4441c85cae8a8de1159ed5`<br>`bcd6415cfad8cd6fe0b6366c1d125193` |
| *C. reinhardtii* | Craig et al. (2021), supplemental data set `tpc.00468.2020-s07.txt`, species extract | 297 | 23 | 2 | `9b234c71f5fb86ef6cd8285adeef391b`<br>`0a4f3bdc934dfd55c79ffc61a78cd748` |
| *Z. mays* | `maizeTE02052020` (EDTA snapshot) | 1,472 | 0 | 5 | `4173cec5fea136ae8c9db3765e33ffa5`<br>`c10d4fa6029f5d81e56eb573a4641c60` |
| *C. briggsae* | RepBase 29.10 extract, taxid 6238 | 218 | 0 | 15 | `c5ff23c72a5f3fa9d64bc79a69390461`<br>`7b9acd5a4fb2590d27e577a983ef29ec` |
| *G. gallus* | RepBase 29.10 extract, taxid 9031 | 151 | 52 | 29 | `0d890d15ae950745daca828cc9aebda3`<br>`e86de8d9bc6cb826d211ac473f9bdd0b` |
| *T. guttata* | RepBase 29.10 extract, taxid 59729 | 348 | 51 | 17 | `d848f0c7d1426e90d225f3519fe1780a`<br>`813d697af64c9c03e35ad44656625362` |
| *M. musculus* | RepBase 29.10 extract, taxid 10090 | 1,056 | 159 | 28 | `4ad7f65cecdc4b0a0870488a177eee2c`<br>`5dac7c512cf6978df65c96284fc259c3` |
| *D. rerio* | Dfam 4.0, taxid 7955 (15 July 2026) | 1,696 | 9 | 35 | `e81eb9b0f4740b530bf1546471e7f5f9`<br>`2e9f00f394a34f286b134a3717d5e91e` |
| *B. hordei* | Qian et al. (2023), curated FASTA `B_hordei_TE_manually_curated_consensus_library.fasta` | 344 | 6 | 3 | `d04dd73a23c2b8f1ddeac79dbcb1a478`<br>`a3b5b0c9e1d11a8aaacec945a6fd3bb3` |
| *Ectocarpus* sp. 7 | Dinatale et al. (2025), Additional file 1, `13059_2025_3742_MOESM1_ESM.fa` | 440 | 133 | 55 | `45afdfb4539400f8f7c915c1fa57bb4a`<br>`2bfc7d007752ed5bc73d8312e941a245` |

The three EDTA library files are pinned to commit `013462e3e5eff56591d486c99db030d8ac443ec0`. RepBase extracts from `RepBase29.10.fasta` include records assigned to the species and its ancestral clades, using the NCBI taxonomy. Dfam 4.0 extracts use the species clade and its descendants. The machine-readable manifest is `supp/reference_libraries.tsv`.

### Supplementary figures

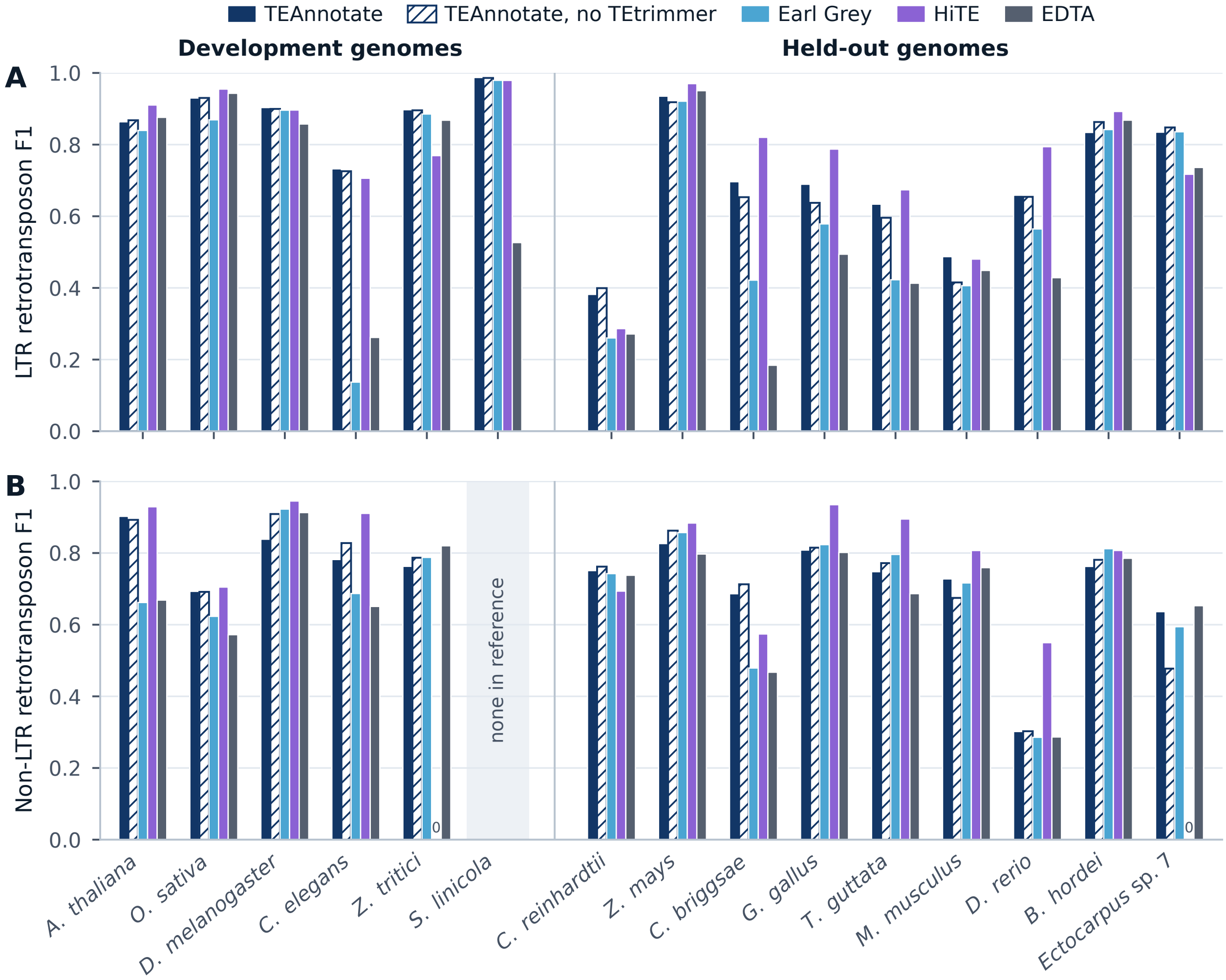


**Figure S1:** Library accuracy for retrotransposons. (A) LTR and (B) non-LTR retrotransposon F1 of each library against the reference annotation (`lib-test.py`). The hatched bar is *TEAnnotate* without TEtrimmer. HELIANO, which detects only Helitrons, is not shown. Shaded genomes have less than 1 kb of reference annotation for the order.

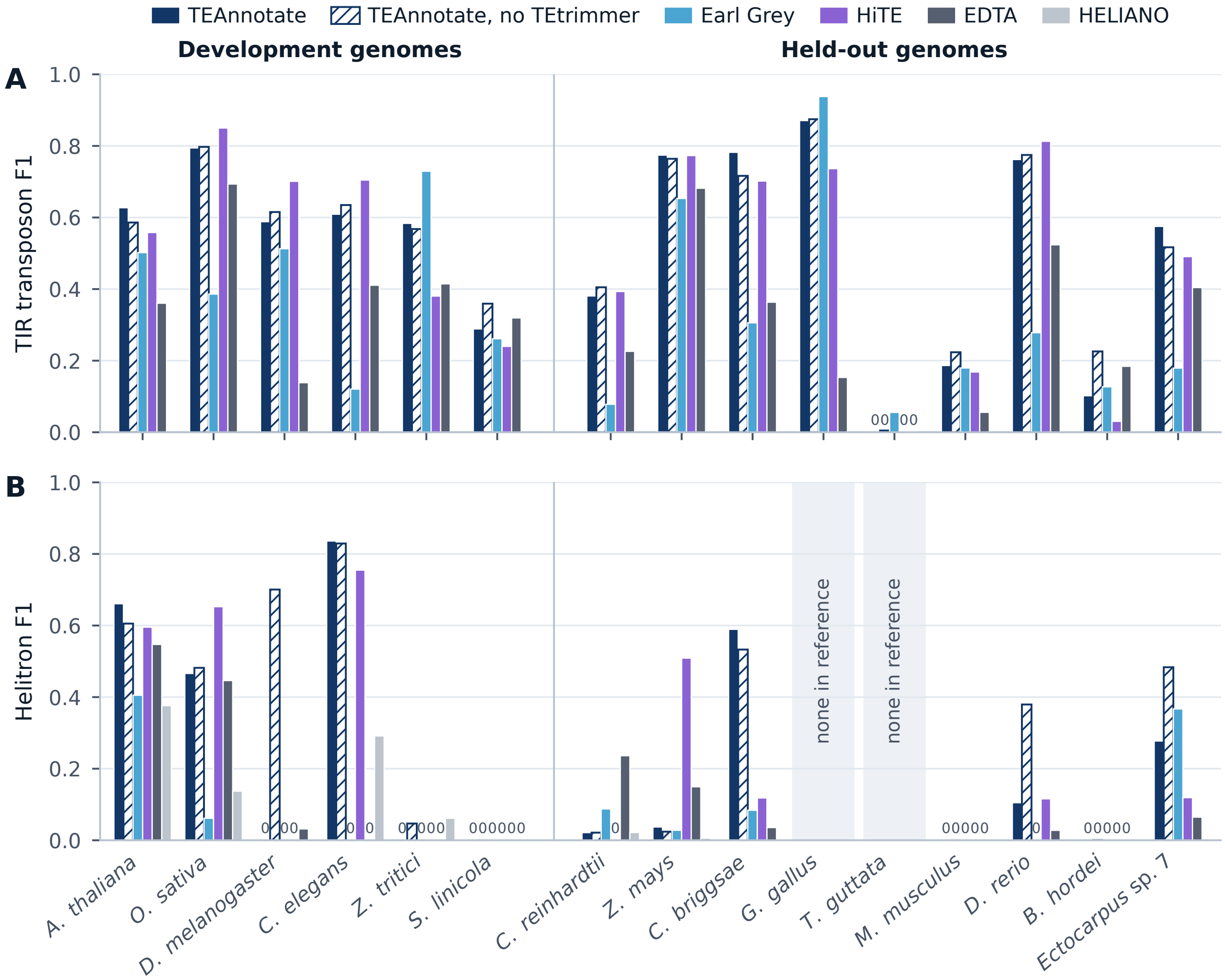


**Figure S2:** Library accuracy for DNA transposons. (A) TIR transposon and (B) Helitron F1 of each library against the reference annotation (`lib-test.py`). The hatched bar is *TEAnnotate* without TEtrimmer; HELIANO is shown only for Helitrons and was run on the plant-route genomes and the development genomes. Shaded genomes have less than 1 kb of reference annotation for the order. In the animal and fungal development genomes, Helitron scores rest on one or two reference families.
